# A systematic mechanistic interrogation of machine learning-inferred biological associations

**DOI:** 10.64898/2026.12.26.776381

**Authors:** Mohammed Bendaoud, Kajal Charan, Neelam Sharma, Cemal Erdem

## Abstract

Understanding complex biological systems requires computational models that are both data-driven and mechanistically interpretable. While artificial intelligence (AI) and machine learning (ML) tools effectively uncover patterns in large datasets, they often lack causal grounding, whereas mechanistic models enable causal reasoning but are limited by scalability and parameterization. Here, we present a proof-of-concept framework that bridges these approaches to support causality exploration. We combine MOBILE, which identifies context-specific gene and pathway associations from multi-omics data, with SPARCED pipeline for large-scale mechanistic modeling. We test whether statistical associations can be mechanistically explained, where agreements support causal hypotheses and discrepancies reveal missing biological knowledge or modeling gaps. MOBILE-derived associations are used to *in silico* evaluate gene downregulation or overexpression perturbation responses. Focusing on associations involving genes already represented in the latest SPARCED-IFNG model, we ensure biological consistency and enable the direct mechanistic interrogation. Of 38 overlapping associations, four passed all filters and were simulated. The two HGF-specific associations (GRP-JUN and SPRY2-PI3K) were reproduced by the existing model topology, whereas the two IFNG-specific ones (CASP8-MCL1 and PIK3R1-CASP8) were not, and in both negative cases the simulations identify the feature of the model that prevents a response. Overall, this framework demonstrates how integrating statistical and mechanistic models can reduce spurious findings and improve biological insights.

## Introduction

Understanding complex biological systems and disease mechanisms requires models that are both data-responsive and mechanistically grounded. Artificial intelligence and machine learning models excel at extracting patterns and associations from large, heterogeneous datasets, but often lack interpretability. Conversely, the so-called mechanistic models encode biological knowledge and enable causal reasoning, yet usually are limited by incomplete context-specific parameterization and scalability. Integrating these paradigms offers a powerful strategy to advance biological discovery (1–4).

Recent computational efforts have increasingly sought to bridge statistical data-driven inference with mechanistic network modeling to balance predictive scalability and biological interpretability (2). Machine learning approaches -ranging from linear regression and Bayesian networks to deep neural architectures- can infer genome-wide regulatory networks from multi-omics perturbation screens, or can efficiently identify candidate regulators and predictive biomarkers from large-scale molecular datasets (5). However, ML methods frequently output thousands of unvalidated candidate links containing statistical artifacts, indirect interactions, and confounding context dependencies (6,7). Mechanistic models provide an explicit representation of causal processes and can generate interpretable predictions under perturbation (8). ODE-based dynamic frameworks, like SPARCED (9), encode granular physical knowledge (e.g., transcription, translation, complexation, and enzymatic phosphorylation kinetics) and provide mechanistic grounding at the expense of manual curation and parameter calibration. While recent studies like MEMMAL (10) demonstrate the utility of expanding mechanistic models by appending newly inferred links, interrogating candidate interactions within an established model topology would offer a controlled framework to test causal plausibility without introducing structural model over-fitting.

Despite growing interest in combining these paradigms, practical workflows that systematically connect context-specific statistical associations to mechanistic hypothesis testing remain limited. One challenge is that large numbers of inferred associations are difficult to interpret biologically, while mechanistic models cannot feasibly evaluate all possible interactions in a data-rich setting. This motivates approaches that leverage data-driven methods for hypothesis generation and mechanistic models for hypothesis prioritization and causal assessment. Here, we use this synergy to filter and validate data-driven candidates against dynamic mechanistic predictions and introduce a framework that combines data-driven association discovery with large-scale mechanistic modeling to move from correlation toward mechanistic explanation in a biologically interpretable manner. First, we employ MOBILE (11), a tool for extracting context-specific gene-gene and pathway-level associations from multi-omics and perturbation datasets. It enables identification of statistically robust, condition-dependent relationships that reflect latent regulatory programs active in specific contexts (10,12,13).

To test and interpret these inferred associations, we next integrate the MOBILE outputs with the SPARCED pipeline, a scalable framework for constructing and simulating mechanistic, intracellular signaling and gene-regulatory network models (9,14). In contrast to our recent proof-of-concept work (10) showing how expansion of SPARCED with newly inferred connections enables new gene regulatory effect explorations, here we specifically focus on investigating associations where both candidate genes are already represented in the latest SPARCED-IFNG model (9). This way, we ensure biological plausibility, minimize model editing uncertainty, and enable immediate causal mechanistic interrogation.

Within this integrated workflow, MOBILE-inferred associations are mapped against the SPARCED-IFNG network. The possible interactions are then systematically tested through *in silico* perturbations to evaluate whether the mechanistic model can reproduce the inferred associative effects and help define possible linkages in between. Discrepancies between predicted associations and mechanistic simulation results highlight missing regulations, context-dependent signaling rewiring, or nonlinear dynamics requiring further refinement. The MOBILE and SPARCED combination leverages the complementary strengths of both approaches (Table 1).

**Table 1:** Comparison of MOBILE, SPARCED, and the integrated framework. MOBILE identifies context-specific associations from multi-omics data but does not provide mechanistic explanations. SPARCED enables mechanistic interpretation through simulation but has limited capacity for data-driven candidate prioritization. The integrated framework combines both approaches, enabling context-specific hypothesis generation, mechanistic evaluation, and filtering of unsupported associations.

| **Approach** | **Mechanistic interpretation** | **Context specificity** | **False-positive filtering** |
|---|---|---|---|
| MOBILE only | No | Yes | No |
| SPARCED only | Yes | Possible | N/A |
| Integrated framework | Yes | Yes | Yes |

This approach enables bidirectional learning: statistical modeling guides hypothesis generation by prioritizing context-specific associations, while mechanistic modeling provides interpretability, a consistency check against known mechanisms, and biologically meaningful predictions. Compared to a naive all-to-all comparison, we only test the four candidates that pass all filters, out of 38 overlapping associations. Specifically, we find that RASGRP downregulation lowers cJUN levels by more than 70% in HGF stimulated cells, while the change stays below 3% with EGF or IFNG+EGF stimulation. A similar HGF-specific response was seen between SPRY2 and PI3K/AKT signaling, again with little change under other stimulation conditions.

For the IFNG-specific condition, the two inferred associations were between CASP8 and MCL1 or PIK3R1. Downregulating CASP8 at the protein level produced only small changes in the apoptosis cascade and none in Bcl2/MCL1 axis, and these changes were identical in the EGF-only and HGF-stimulated scenarios. The PIK3R1 perturbation caused no change in CASP8-associated species because the lumped PI3K regulatory subunit remains in excess over the catalytic subunit. These results demonstrate that mechanistic simulations can distinguish statistically inferred associations that are compatible with existing network dynamics from those the current model structure does not support. The unsupported cases, in turn, point to specific features of the model.

Overall, our framework exemplifies how statistical (ML/AI)-mechanistic model synergy can support robust hypothesis testing. By focusing on shared molecular entities within curated SPARCED-IFNG model, our framework is extensible to other signaling and regulatory systems.

## Methods

### Data-driven association inference with MOBILE

The context-specific associations for stimulation conditions PBS, EGF, HGF, OSM, IFNG, BMP2, and TGFB1 were inferred via MOBILE in the MCF10A dataset (11), both protein-mRNA and mRNA-DNA level lists (Figure 1 and Supplementary Files 1-7). The lists are screened for HGNC identifiers and only kept annotated features (Table 2). Next, the genes within the SPARCED-IFNG model are identified and three non-annotated or mutated gene forms (PPN, PPX, EGFRvIII) are removed to a total of 146 genes (Supplementary File 8). Then, the associations where at least one or both interactors are SPARCED genes are extracted (Supplementary File 9). The latest lists are the overlap between the LINCS datasets and the SPARCED-IFNG gene list.

**Figure 1:**
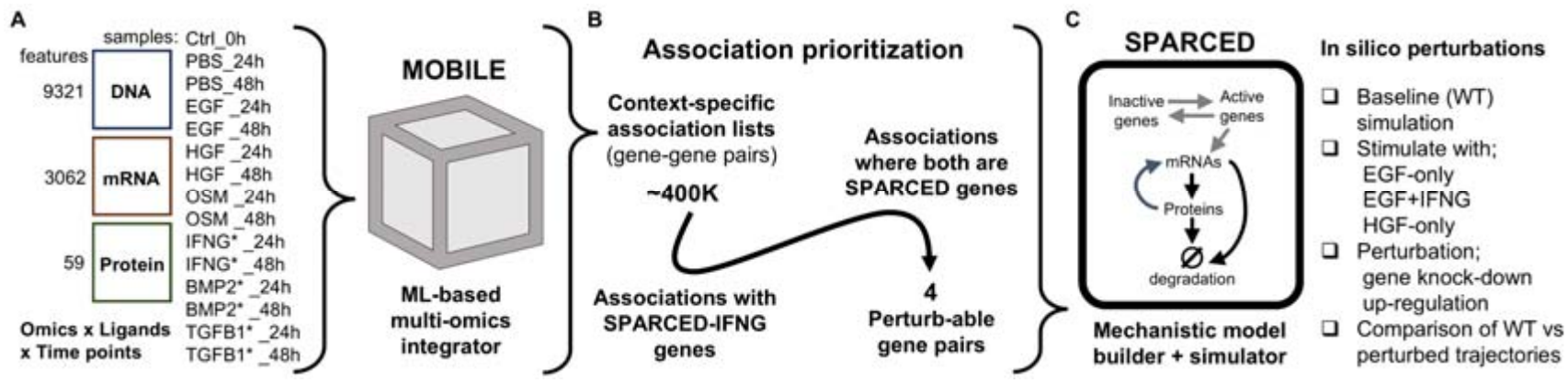
Data-driven association discovery and mechanistic model overlap pipeline. (A) Overview of input data dimensions and sequential filtering steps linking machine-learning-derived associations to mechanistic model topology. Multi-omics data from the LINCS MCF10A dataset, comprising DNA (9,321 features), mRNA (3,062 features), and protein (59 features) across seven ligand stimulation conditions (PBS, EGF, HGF, OSM, IFNG*, BMP2*, TGFB1*) at 24 and 48 hours, were processed using the MOBILE pipeline. (B) Context-specific gene-gene association lists (∼400K total context-specific pairs across conditions) were screened for representation within the SPARCED-IFNG model topology. Candidate lists were sequentially filtered for pairs where both molecular entities are represented in SPARCED (38 overlapping associations) and evaluated for single-context specificity, simulation feasibility, and removal of direct ligand/receptor interactions, yielding four candidate associations. (C) Schematic of the SPARCED model simulation setup, illustrating in silico perturbations (downregulation or overexpression) evaluated against baseline wild-type (WT) trajectories under EGF-only, EGF+IFNG, and HGF-only ligand stimulation regimes. * denotes conditions with additional EGF stimulation per experimental setup.

**Table 2:** Data-driven, context-specific gene-gene association numbers inferred for all LINCS MCF10A dataset ligand stimulation conditions and corresponding filtering steps. * denotes conditions with additional EGF stimulation per experimental setup.

| **Ligand** | **Context-specific pairs** | **One is a SPARCED gene** | **Only with HGNC identifiers** | **Both are SPARCED genes** | **Not in STRING** | **Within single-context** | **Perturb-able in SPARCED now** |
|---|---|---|---|---|---|---|---|
| PBS | 57058 | 1525 | 1431 | 7 | 6 | 2 | - |
| EGF | 48467 | 1229 | 1156 | 6 | 6 | 1 | - |
| HGF | 47968 | 1361 | 1269 | 9 | 8 | 5 | 2 |
| OSM | 59356 | 1590 | 1506 | 10 | 9 | 5 | - |
| IFNG* | 70433 | 1953 | 1852 | 11 | 10 | 6 | 2 |
| BMP2* | 51564 | 1346 | 1256 | 9 | 9 | 5 | - |
| TGFB1* | 62874 | 1757 | 1640 | 8 | 7 | 4 | - |
| **Total:** | 397720 | 10761 | 10110 | 60 | 55 | 28 | 4 |

Each MOBILE list reports, for every association, the coefficient of the model trained on all seven conditions (FULL) and of seven models each trained without one ligand condition (leave-one-ligand-out; LOGO). An association is called specific to a ligand condition when its presence differs between the FULL model and the model trained without that ligand (11). The association may thus be present only when the ligand data are included or only when they are excluded, and the sign of the coefficient indicates the direction of the relationship. Both pieces of information are used below to state the expected simulation outcome of each candidate.

### Association list exploration and filtering

The association lists are explored if there are any literature-known interactions (Table 2). Out of 60 total “SPARCED” interactions, there were 38 unique ones, of which five showed some evidence for curated interactions in STRING database (15) and there were two self-associations (Supplementary File 9). That means 82% (31/38) of the inferred associations had no literature evidence for possible direct links in between the genes of interest. Although the lack of literature evidence does not imply biological implausibility, the high proportion of previously unreported associations suggests that the overlap list contains a mixture of potentially novel context-specific relationships and false-positive associations. This makes the list well suited for evaluation through mechanistic simulations.

The candidate connections are further filtered for single-context specificity (-4), stimulation ligand pathway representation in SPARCED (-16), and SPARCED-specific simulation constraints (e.g., kept constant protein levels in cell cycle module) (-3). The remaining list of eight associations were either HGF (JUN-RASGRP1, PIK3CD-SPRY2, CASP7-ERBB4) or IFNG (CASP8-MCL1, CASP8-PIK3R1, PDGFB-PRKCB, PMAIP1-ERBB2, PMAIP1-IGF1) context-specific. Of these, the four that contain a ligand or receptor gene (CASP7-ERBB4, PDGFB-PRKCB, PMAIP1-ERBB2, PMAIP1-IGF1) are excluded in the first round, because perturbing a ligand or receptor would trivially change the response and require further assumptions about the stimulation conditions. In addition, IGF1 and PDGFB are not expressed in the model currently. We nevertheless provide the scripts to carry out all eight perturbations (github.com/erdemlab/mo-sp).

### SPARCED model set-up

The SPARCED version with no stoichiometric matrix and IFNG-SOCS1 pathway incorporation is chosen as the starting point in this work (10). In short, the starting model had 149 genes, 110 nascent proteins, 33 gene regulatory events, and 1600 species in total. The input files (Supplementary Files 10-15) and scripts are deposited at github.com/erdemlab/mo-sp and available as a Docker image at hub.docker.com/repository/docker/cerdem/mo-sp. Two model types are compiled: one hybrid (9) and one fully deterministic (16). All simulations reported here use the deterministic model, so every trajectory is a single, reproducible run.

### SPARCED model testing with new association candidates

The starting model is sequentially tested with a single new perturbation. The corresponding gene activation/inactivation, mRNA transcription, protein translation, and degradation reaction rate constants are set to zero one-by-one or in combination. A downregulation is simulated by stopping a synthesis step of the gene product (gene activation or protein translation) and, where the protein is long-lived, by also accelerating its degradation. An overexpression is simulated by stopping the degradation of the mRNA (Table 3). Because the model lumps paralogs into one protein, the gene actually perturbed can differ from the gene named by MOBILE. For instance, RASGRP1 and PIK3CD have zero expression in the MCF10A input data (Supplementary File 13), and the SPARCED protein GRP is produced from RASGRP3 mRNA only. Similarly, the catalytic subunit PI3KC1 is translated from PIK3CA and PIK3CB (PIK3CD/G are zero). Therefore, the GRP and SPRY2 tests address RASGRP3-JUN and SPRY2-PIK3CA/CB pairs.

**Table 3:** Context-specific association candidates selected for mechanistic evaluation in SPARCED-IFNG model. Candidate associations were selected following overlap and feasibility filtering. Expected outcomes correspond to the context-specific relationships inferred by MOBILE and subsequently tested through *in silico* perturbation experiments. β are the association coefficient values.

| **Context** | **Association** | **Perturbation** | **Expected outcome** |
|---|---|---|---|
| HGF | GRP → JUN<br>(β = +0.20) | GRP downregulation | HGF-specific JUN alteration |
| HGF | SPRY2 → PI3K<br>(β = −0.089) | SPRY2 upregulation | HGF-specific PI3K alteration |
| IFNG (+EGF) | CASP8 → MCL1<br>(β = +0.004) | CASP8 downregulation | IFNG-specific MCL1 alteration |
| IFNG (+EGF) | PIK3R1 → CASP8<br>(β = +0.098) | PIK3R1 downregulation | IFNG-specific CASP8 alteration |

Every association test case (gene-gene pairs) is simulated via a new dedicated Jupyter notebook (github.com/erdemlab/mo-sp). While one gene product is perturbed, the other gene of the association pair and its products are investigated for notable changes, especially at 24 and 48 hours of simulation, recapturing experimental data time points (17). Changes are reported as the percent difference from the unperturbed trajectory at the same time point. This approach does not assume a direct interaction between the two genes. Instead, it evaluates whether a mechanistic path already exists within the model that can explain the association inferred by MOBILE. Consequently, agreement between inference and simulation is interpreted as mechanistic support for the observed association rather than proof of direct regulation.

The models are run in a replicative manner with the experimental conditions. Starting from the model initial state, cells were first simulated for 1000 hours without ligands to reach a steady state, followed by a calibration period of 24 hours with 0.02 nM IGF1 stimulation to capture cellular conditions different from a serum-starved state, as previously described in (9). Then, 48 hr simulations with EGF (1.56 nM), EGF+IFNG (1.56 nM + 1.18 nM), or HGF (0.5 nM), with IGF1 kept at 0.02 nM, are carried out starting from the end point of the IGF1 calibration. The perturbation is applied at the start of this 48-hour window, and model states are recorded every 30 seconds. The selected protein, protein complex, and mRNA levels are then compared both qualitatively and quantitatively.

### Code availability

The scripts used in this work are available at the GitHub repository github.com/erdemlab/mo-sp and at hub.docker.com/repository/docker/cerdem/mo-sp:v1.1.0.

## Results

### MOBILE and SPARCED gene-list representation overlap enables exploration of candidate mechanisms between gene products

The inferred list of associations and sequentially selected list of perturbation candidates are listed in Supplementary File 9. The final top four cases are shown in Table 3, with the perturbed and observed gene products and expected outcomes listed.

### GRP downregulation induces changes in cJUN when stimulated with HGF but not with EGF or IFNG+EGF

RASGRP1 and RASGRP3 are catalytic guanine nucleotide exchange factors (GEFs) represented within the SPARCED-IFNG model, facilitating the exchange of GDP for GTP on RAS proteins downstream of receptor tyrosine kinases (RTKs) (18,19). RASGRP activation bridges lipid second-messenger dynamics (such as DAG) with downstream MAPK cascade activation, influencing AP-1 complex transcription factors, including cJUN. Here, MOBILE predicted that altering GRP (RASGRP) levels would selectively alter JUN dynamics specifically under HGF stimulation, without a strong change under IFNG (+EGF) stimulation. The inferred effect was restricted to HGF stimulation despite both HGF and IFNG(+EGF) conditions can activate MAPK signaling cascade. This suggests that the inferred relationship reflects context-dependent network activity rather than a constitutive regulatory mechanism and supports the ability of MOBILE to identify stimulation-specific associations. Indeed, previous literature has suggested RASGRP3 as an HGF responsive protein, functioning through Akt rather than MAPK (18).

In the SPARCED-IFNG model, RASGRP1 and RASGRP3 genes translate into one GRP protein, which is activated by diacylglycerol (DAG). Since RASGRP1 was not expressed in the MCF10A input data, the simulated perturbation acts only on RASGRP3. The RASGRP (GRP in short) downregulation markedly suppressed free cJUN by 73% and phosphorylated cFos-cJUN by 82% at 48 hours in the HGF-stimulated context, mirroring the context-specific association inferred by MOBILE (Figure 2 and Table S1). The simulations also showed where the specificity comes from. GRP lowers RAS-GTP and phosphorylated ERK in every condition, but by 31% in HGF and only 15% in EGF stimulation. Under HGF, a larger share of RAS activation runs through the Met-PLCγ-DAG-GRP branch, whereas EGFR-family dimers activate RAS mainly through GRB2-SOS adapter action. JUN transcription is induced by the phosphorylated cFos-cJUN complex through steep positive feedback (Hill coefficient=3). Within the HGF stimulation condition, this feedback is engaged and JUN mRNA is four times its basal level, thus the 31% ERK loss collapses the JUN mRNA levels by 74% in the GRP downregulated scenario. The JUN mRNA is already at its basal level under EGF and IFNG+EGF stimulation and the amplification from ERK to JUN is therefore 2.4-fold under HGF but absent under EGF. Consistently, 82 model species showed a concentration change by more than 10% under HGF stimulation (perturbation vs wild-type) but only 39 under EGF conditions (Figure 3).

**Figure 2:**
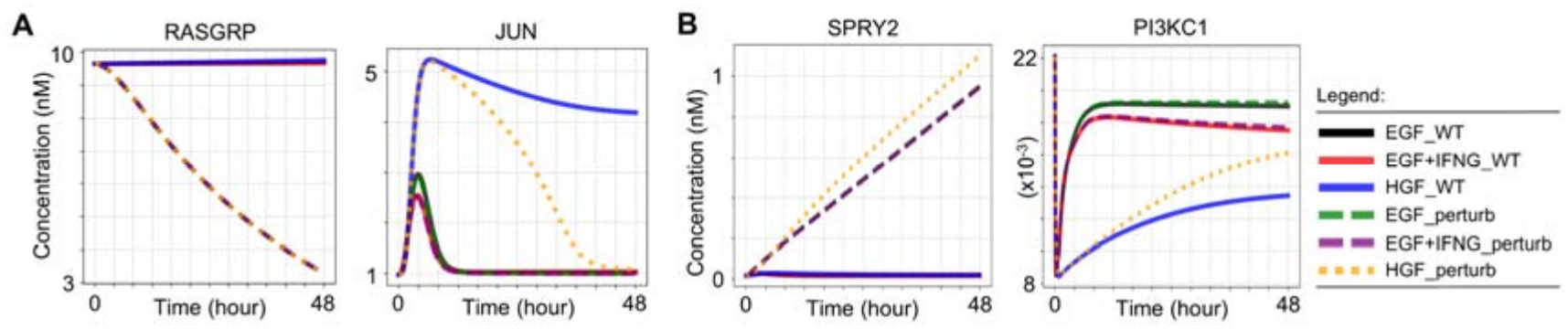
Context-specific mechanistic support for MOBILE-inferred HGF associations. The RASGRP-JUN (A) and SPRY2-PIK3CD (B) associations identified by MOBILE were evaluated in SPARCED-IFNG through targeted gene perturbations. For each analysis, the indicated gene or gene product was perturbed and downstream effects on associated species were monitored during simulation. The trajectory plots show representative responses of selected species under control and perturbed conditions. (A) Perturbation of GRP family signaling resulted in altered cJUN-associated dynamics. (B) SPRY2 perturbation affected PI3K-related species, supporting the corresponding HGF-specific associations inferred from multi-omics data. Together, these results demonstrate that existing mechanistic network structure can explain a subset of statistically inferred associations without introducing additional regulatory interactions.

**Figure 3:**
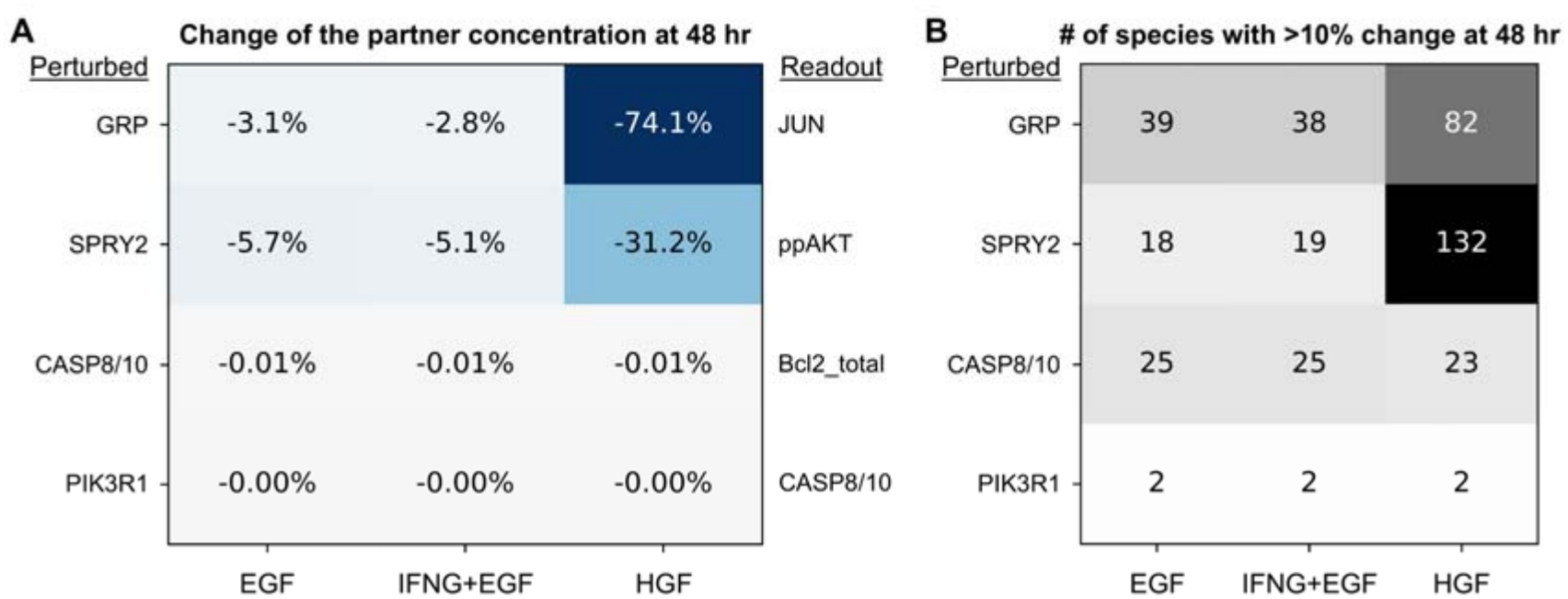
Quantitative comparison of the tested associations. (A) Percent concentration change at 48 hours of the readout that corresponds to the MOBILE partner gene, in each stimulation condition: GRP downregulation, SPRY2 overexpression, CASP8/10 downregulation, and PIK3R1 downregulation (Supplementary Text and Table S2). (B) Number of model species whose 48 hours level differed from the unperturbed simulation by more than 10%, among the species with an unperturbed level above 0.0001 nM.

### SPRY2 overexpression induces changes in PI3K signaling when stimulated with HGF but not with EGF or IFNG+EGF

The second MOBILE association candidate was between Sprouty homolog 2 (SPRY2) and PIK3CD. SPRY2 functions as a key negative feedback regulator of receptor tyrosine kinase (RTK) signaling by sequestering adaptor proteins (such as GRB2) and receptor complexes, thereby attenuating downstream Ras/MAPK and PI3K/AKT cascade activation (20,21). The PIK3CD isoform is not expressed in the MCF10A input data but translates into PI3KC1 protein, which represents a consolidated catalytic class of Class IA phosphoinositide 3-kinases responsible for PIP3 generation and downstream survival signaling. In the SPARCED-IFNG model, PI3KC1 is produced from PIK3CA and PIK3CB mRNAs and thus our perturbation test addresses this lumped catalytic subunit rather than PIK3CD specifically. SPRY2 is represented by a single protein (Sp) that binds and sequesters ligand-bound receptor dimers, including EGFR-family and HGF-Met dimers.

The SPRY2 overexpression was simulated by setting the SPRY2 mRNA degradation rate to zero, raising the SPRY2 protein concentration by 50-fold within 48 hours (Figure 2). Under HGF stimulation, the model then showed a strong modulation of PI3K signaling and of the downstream IP3 and DAG dynamics, while EGF and IFNG+EGF stimulation conditions remained almost unaffected (Figure 2). Briefly, the phosphorylated Met fell by 47%, PIP3 by 25%, and phosphorylated AKT by 31% at 48 hours under HGF, against changes below 6% under EGF or EGF+IFNG. The PI3KC1 species is the free catalytic subunit, which rose by 20% under HGF because fewer activated receptor dimers are available to recruit it. The receptor bound PI3K1, PIP3, and ppAKT are the functional readouts and all showed a decrease upon perturbation. The direction of the simulated response, SPRY2 up and PI3K signaling down, agrees with the negative coefficient of the PIK3CD-SPRY2 association (Table 3).

Altering SPRY2 levels also induced changes in ERK signaling under HGF/MET receptor signaling, inline with previous literature (22). The phosphorylated ERK fell by 21% under HGF and by less than 1% under EGF or IFNG+EGF, indicating an effect on receptor-level that reaches both the PI3K and ERK branches.

### IFNG-specific perturbation candidates do not induce significant changes

In contrast to the HGF-specific associations, the IFNG-associated perturbations in SPARCED showed limited agreement with the MOBILE predictions. The inferred associations linked Caspase 8 (CASP8) either to the anti-apoptotic protein MCL1 or to the PI3K regulatory subunit PIK3R1. To mechanistically evaluate these regulatory candidates, we performed *in silico* downregulations of CASP8 and PIK3R1 within SPARCED-IFNG model.

First, the CASP8 was downregulated at the protein level, by stopping the translation of pro-caspase-8 (pC8) from CASP8 and CASP10 mRNAs and increasing pC8 degradation by ten-fold, which removes 98% of pC8 within 48 hours (Figure 4). Stopping CASP8 transcription alone would have removed only a quarter of the protein in this timeframe, because the pC8 half-life is 82 hours in the model and pC8 is also translated from CASP10 mRNA. The loss of pC8 lowered active caspase-8 and truncated Bid concentrations by about 90% and cleaved PARP (cPARP) by 18% at 48 hours, identically in the EGF, EGF+IFNG, and HGF conditions. The Bcl2 family pool that MCL1 mRNA translates into, namely Bcl2c (a lumped BCL2/BCL2L1/MCL1 protein), changed by less than 0.02% (Figure 4). The reason for almost no observable change in Bcl2 level is structural. In SPARCED-IFNG model, the Caspase-8 reaches the Bcl2 family only through truncated Bid, which binds Bcl2c reversibly and no reaction links Caspase-8 to the synthesis or degradation of Bcl2c. The CASP8-MCL1 association therefore cannot be reproduced by the current model topology in any context. The simulations showed a small, non-context-specific apoptotic response rather than the IFNG-restricted relationship predicted by data-driven inference.

**Figure 4:**
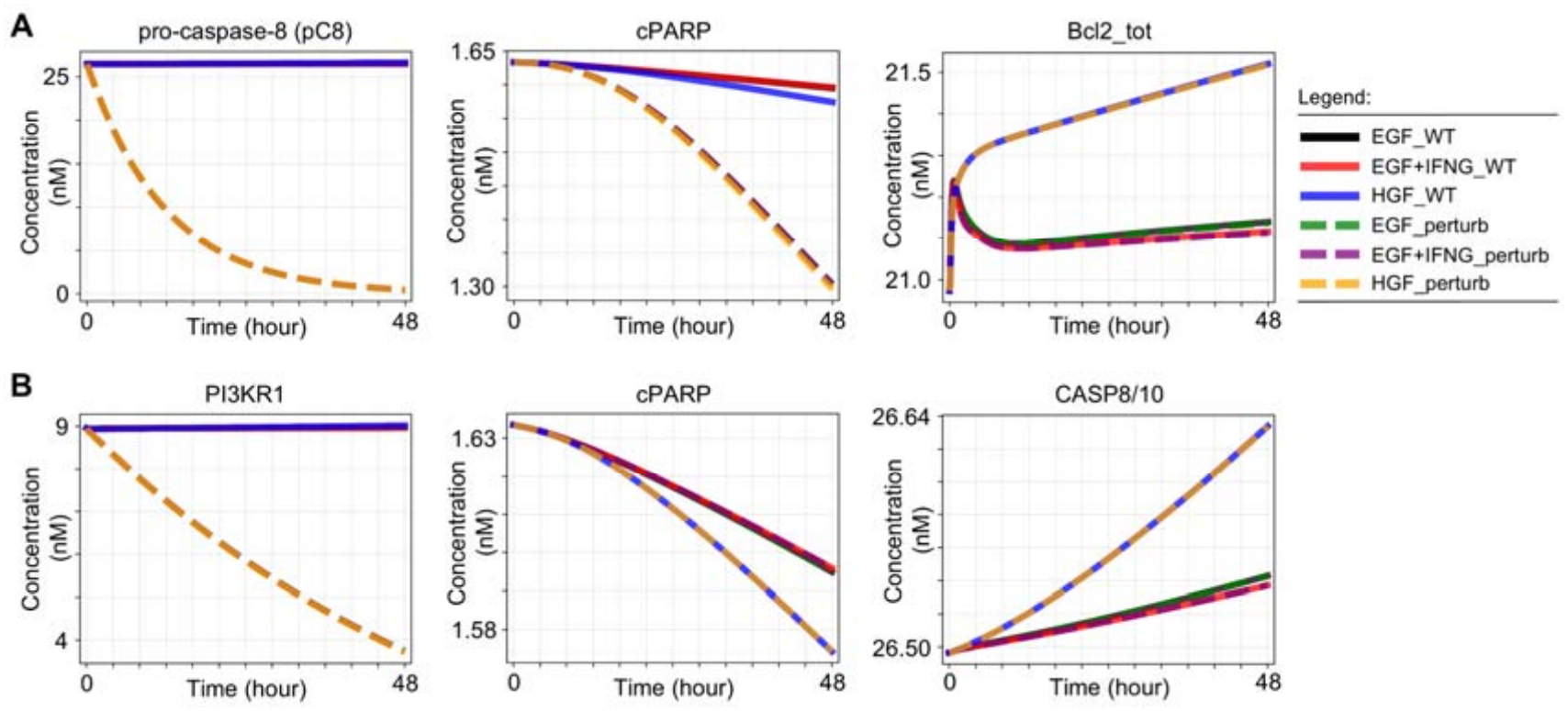
Evaluation of the IFNG-specific MOBILE associations in SPARCED-IFNG. (A) CASP8-MCL1 and (B) PIK3R1-CASP8 association pairs were tested through *in silico* perturbation experiments. Time-course simulations show representative responses of the perturbed genes and selected apoptosis-related species, including cPARP, total BCL2, and CASP8/10 complexes. (A) CASP8 perturbation altered multiple apoptosis-associated species but did not produce an IFNG-specific response. (B) In contrast, PIK3R1 perturbation caused minimal changes in CASP8-associated species.

Likewise, stopping PIK3R1 translation produced no detectable change in CASP8 activation or downstream apoptotic markers in any simulated condition (Figure 4). The lumped regulatory subunit PI3KR1 concentration fell by 58% at 48 hours, but cPARP and the CASP8/10 observable concentrations only changed by less than 0.01%. Receptor bound PI3K1 and phosphorylated AKT concentration dropped by about 1%, and only two model species showed changes by more than 10% (Figure 3). Again, we explored the simulations to answer why. The SPARCED model lumps PIK3R1-4 isoforms into one regulatory subunit (PI3KR1) present at about 11 nM, of which about 9 nM is free, against about 2 nM of the catalytic subunit PI3KC1 in total. The free regulatory subunit is thus in roughly four-fold excess over all the catalytic subunit, and the downregulation removes only part of this unused reserve. To investigate if changing this stoichiometric buffering would induce the expected changes, we raised the synthesis of the catalytic subunit, both PIK3CA and PIK3CB translation rate constants increased by 4x, 9x, or 20x fold, with model re-equilibration at each level (Figure S1). At 4-fold synthesis, the catalytic subunit concentration (8.4 nM) exceeds the regulatory subunit levels, and the free regulatory reserve shrinks to 1.5 nM, and the PI3KR1 knockdown then lowers PIP3 by 27% and phosphorylated AKT by 35% at 48 hours under EGF+IFNG (21% under HGF), with 70 instead of 2 species changed by more than 10% (Figure 3). At 9- and 20-fold increased PI3KC1 synthesis conditions, the response saturates at about -32% for PIP3 and -41% for phosphorylated AKT. Active caspase-8 concentrations, however, changed by less than 0.5% at every synthesis level and in every condition (Figure S1). The PIK3R1 downregulation therefore failed to induce changes in CASP8 and hence the association cannot be explained by the current topology. It may reflect an indirect co-expression relationship or a regulatory mechanism not represented in the model. Taken together, these observations illustrate that not all statistically inferred associations are supported by mechanistic simulations, even when both genes are represented within the same model.

For each perturbation, we report the 48 hours change of the MOBILE partner readout in the three stimulation conditions and the number of model species that change by more than 10% (Figure 3). The two HGF-specific associations showed a large change in the predicted context. Moreover, two to seven times more species under HGF-specific perturbations showed significant changes compared to EGF or IFNG+EGF stimulations. The two candidate IFNG-specific associations showed no change of the partner readout in any context (below 0.1%) and the CASP8 downregulation induced changes in the same set of species in every condition. Thus, the GRP-JUN and SPRY2-PI3K connections are classified as supported by SPARCED modeling, whereas CASP8-MCL1 classified as a non-specific downstream effect and the PIK3R1-CASP8 association classified as not supported (Figure 5).

**Figure 5:**
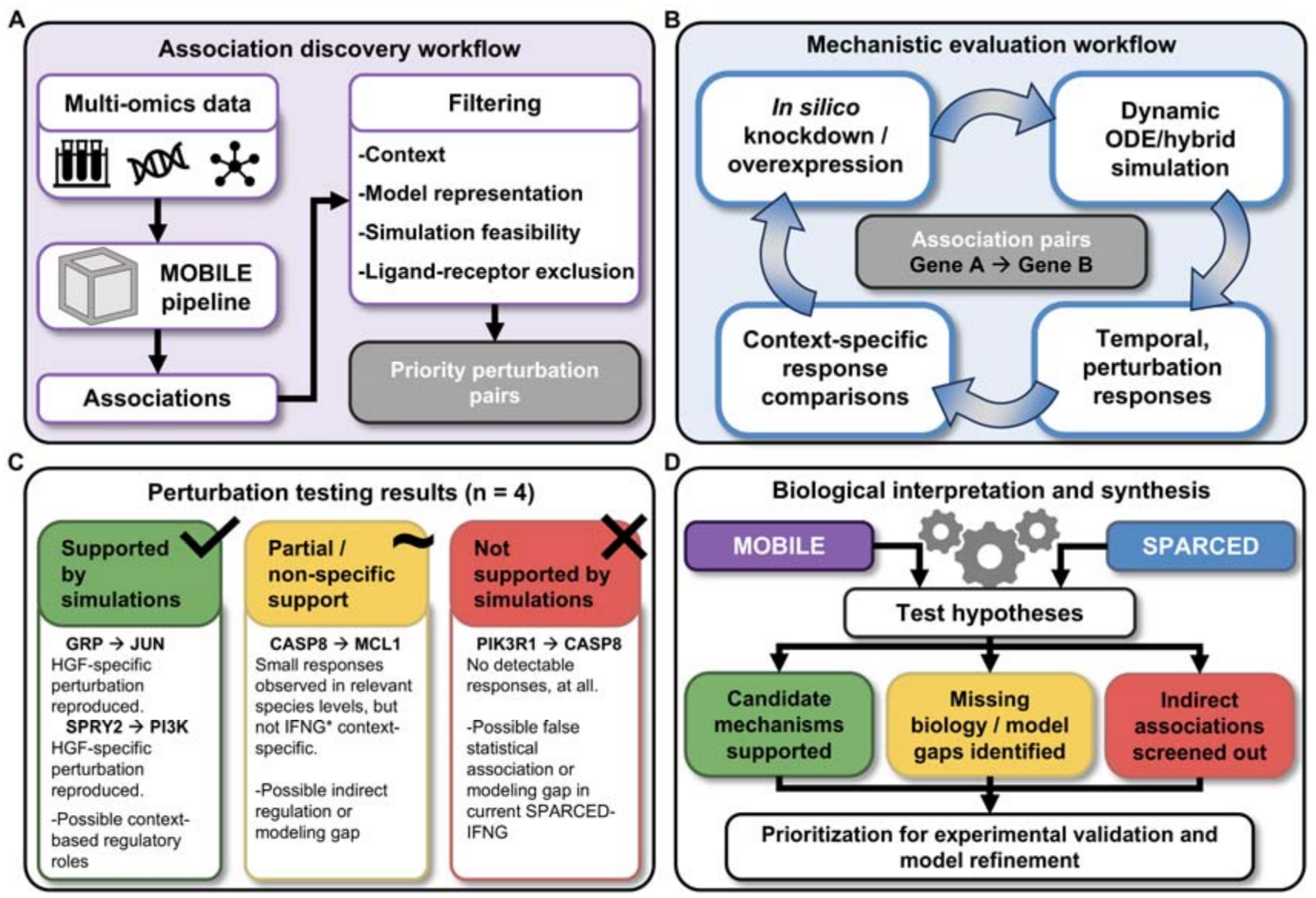
Integrative framework for mechanistic evaluation of data-driven association pairs. (A) Multi-omics datasets are analyzed using the MOBILE pipeline to infer context-specific associations. Candidate pairs are subsequently filtered based on biological context, representation within the SPARCED model, simulation feasibility, and exclusion of ligand-receptor relationships, yielding a set of priority perturbation candidates. (B) Candidate association pairs (Gene A→Gene B) are evaluated through systematic *in silico* perturbations in SPARCED. Gene-specific model parameters governing activation, transcription, translation, or degradation are modified to mimic downregulation or overexpression. Dynamic simulations are performed and resulting temporal responses are compared with MOBILE-derived context-specific predictions. (C) Simulated responses were classified according to their agreement with MOBILE predictions. Supported by simulations (green): GRP→JUN and SPRY2→PI3K reproduced HGF-associated perturbation responses, supporting potential context-dependent regulatory roles. Partial/non-specific support (yellow): CASP8→MCL1 produced measurable effects on target-related species but did not reproduce the predicted IFNG-specific behavior, suggesting indirect regulation, incomplete model representation, or context-independent effects. Not supported by simulations (red): PIK3R1→CASP8 produced no detectable downstream response under the tested conditions, indicating either an indirect association or a regulatory mechanism not represented in the current model. (D) Integration of data-driven inference (MOBILE) with mechanistic simulation (SPARCED) enables classification of inferred associations into (i) supported candidate mechanisms, (ii) potential model or biological knowledge gaps, and (iii) indirect or spurious associations. This framework provides a systematic strategy for prioritizing mechanistic hypotheses for experimental validation and iterative model refinement.

## Discussion

Bridging data-driven machine learning models with detailed mechanistic frameworks represents a critical milestone for robust causal discovery in cancer biology. In this study, we established a systematic filtering and perturbation evaluation workflow that maps multi-omics associations inferred by MOBILE directly onto the SPARCED-IFNG model architecture (Figure 5). By prioritizing candidate pairs already present within the existing mechanistic model topology, we bypassed the uncertainties of network re-engineering and enabled direct quantitative evaluation of four high-priority perturbations selected from 38 overlapping connection candidates (Figures 1 and 5A). The MOBILE inferred context-dependent associations are to be taken as connection candidates only under the corresponding ligand stimulation condition in SPARCED simulations.

The results demonstrate that not all MOBILE-inferred associations are equally supported when evaluated within a mechanistic framework (Figure 5B). While the GRP-JUN and SPRY2-PI3K associations were reproduced in a context-specific manner and therefore support the original hypotheses, the CASP8-MCL1 and PIK3R1-CASP8 associations were not reproduced or only showed non-specific effects (Figure 5C). These discrepancies may reflect indirect regulatory relationships, missing mechanisms in the current model, or limitations of association-based inference. Importantly, both positive and negative outcomes are informative, as they help distinguish associations that are compatible with the current mechanistic understanding from those requiring further investigation. Notably, two of the four tested associations showed context-specific agreement between inference and simulation despite no direct interaction being explicitly encoded between the corresponding genes. This observation suggests that mechanistic models can explain some data-driven associations through existing network topology and emergent pathway behavior alone.

Importantly, here we focused on the applicability of the perturbation testing of the inferred associations rather than exploring new biology. Thus, we mainly report content-dependent changes and in silico traceback the observed shifts while not in vitro follow the plausibility. Moreover, we also did not focus on the direction of the expected vs observed changes, which would become a fourth category of “contradicting results”. For such cases, we argue that an experimental validation is the safest route to start investigating how those associations can happen.

Overall, this work demonstrates how statistical and mechanistic models can be used together to move from association toward mechanistic explanation (Figure 5D). We illustrate how two approaches provide complementary perspectives that can accelerate hypothesis generation, interpretation, and prioritization for experimental follow-up.

## Author Contributions

Conceptualization, CE; Methodology, MB, KC, and CE; Software, MB, KC, and CE; Validation: MB, KC, NS, and CE; Formal analysis: MB, KC, NS, and CE; Resources: CE; Writing-Original Draft: MB, KC, NS, and CE; Writing-Review and Editing: MB, KC, and CE; Visualization: MB and CE; Supervision: CE; Project administration: CE; Funding acquisition: CE.

## Acknowledgments

The Gemini (accessed June 2026) and Claude (accessed December 2026) models were used for parts of scripting in the post simulation analyses.

## Data Availability Statement

No new data are generated in this work, and only previously inferred associations are used as a starting point. The files used are at github.com/erdemlab/mo-sp. The original dataset previously analyzed can be found at (synapse.org/LINCS_MCF10A) and within (11,17).

## References

1. Lai X, Tang J. Integrating AI, mechanistic modelling and network approaches in systems biology for translational research. npj Syst Biol Appl. 2026 Apr 29;12(1):59, s41540-026-00726-y. doi:10.1038/s41540-026-00726-y

2. Noordijk B, Garcia Gomez ML, Ten Tusscher KHWJ, De Ridder D, Van Dijk ADJ, Smith RW. The rise of scientific machine learning: a perspective on combining mechanistic modelling with machine learning for systems biology. Front Syst Biol. 2024 Aug 2;4:1407994. doi:10.3389/fsysb.2024.1407994

3. Mystridis GA, Chatzopoulou F, Patrinos GP, Vizirianakis IS. Artificial Intelligence/Machine Learning and Mechanistic Modeling Approaches as Translational Tools to Advance Personalized Medicine Decisions. Advances in Molecular Pathology. 2022 Nov;5(1):131–9. doi:10.1016/j.yamp.2022.06.003

4. Baker RE, Peña JM, Jayamohan J, Jérusalem A. Mechanistic models versus machine learning, a fight worth fighting for the biological community? Biol Lett. 2018 May;14(5):20170660. doi:10.1098/rsbl.2017.0660

5. Sharma A, Lysenko A, Jia S, Boroevich KA, Tsunoda T. Advances in AI and machine learning for predictive medicine. J Hum Genet. 2024 Oct;69(10):487–97. doi:10.1038/s10038-024-01231-y

6. Badia-i-Mompel P, Wessels L, Müller-Dott S, Trimbour R, Ramirez Flores RO, Argelaguet R, et al. Gene regulatory network inference in the era of single-cell multi-omics. Nat Rev Genet. 2023 Nov;24(11):739–54. doi:10.1038/s41576-023-00618-5

7. Hegde A, Nguyen T, Cheng J. Machine learning methods for gene regulatory network inference. Briefings in Bioinformatics. 2025 Aug 31;26(5):bbaf470. doi:10.1093/bib/bbaf470

8. Qiao L, Khalilimeybodi A, Linden-Santangeli NJ, Rangamani P. The Evolution of Systems Biology and Systems Medicine: From Mechanistic Models to Uncertainty Quantification. Annual Review of Biomedical Engineering. 2025 May 1;27(1):425–47. doi:10.1146/annurev-bioeng-102723-065309

9. Erdem C, Mutsuddy A, Bensman EM, Dodd WB, Saint-Antoine MM, Bouhaddou M, et al. A scalable, open-source implementation of a large-scale mechanistic model for single cell proliferation and death signaling. Nat Commun. 2022 Jun 21;13(1):3555. doi:10.1038/s41467-022-31138-1

10. Erdem C, Birtwistle MR. MEMMAL: A tool for expanding large-scale mechanistic models with machine learned associations and big datasets. Front Syst Biol. 2023 Mar 9;3:1099413. doi:10.3389/fsysb.2023.1099413

11. Erdem C, Gross SM, Heiser LM, Birtwistle MR. MOBILE pipeline enables identification of context-specific networks and regulatory mechanisms. Nat Commun. 2023 Jul 6;14(1):3991. doi:10.1038/s41467-023-39729-2

12. Nissen I, Dakhel S, Chakraborty C, Nygaard AH, Kirkeby A, Hörnblad A, et al. Gene regulatory networks linked to GABA signalling emerge as relevant for glioblastoma pathogenesis [Internet]. Genomics; 2025 [cited 2026 Apr 21]. Available from: http://biorxiv.org/lookup/doi/10.1101/2025.04.30.651564 doi:10.1101/2025.04.30.651564

13. Süer SG, Arnoux J, Lim YY, Dhurve G, Şen R, Erdem C, et al. Bacterial stress responses lower mRNA–protein level correlations. Proc Natl Acad Sci USA. 2026 Sep 22;123(38):e2613102123. doi:10.1073/pnas.2613102123

14. Mutsuddy A, Huggins JR, Amrit AK, Harley-Gasaway AM, Erdem C, Jones ET, et al. Mechanistic modeling of cell viability assays with in silico lineage tracing. Faeder JR, editor. PLoS Comput Biol. 2025 Aug 29;21(8):e1013156. doi:10.1371/journal.pcbi.1013156

15. Szklarczyk D, Kirsch R, Koutrouli M, Nastou K, Mehryary F, Hachilif R, et al. The STRING database in 2023: protein-protein association networks and functional enrichment analyses for any sequenced genome of interest. Nucleic Acids Research (Database issue). 2023;51.

16. Mutsuddy A, Erdem C, Huggins JR, Salim M, Cook D, Hobbs N, et al. Computational speed-up of large-scale, single-cell model simulations via a fully integrated SBML-based format. Kuijjer M, editor. Bioinformatics Advances. 2023 Jan 5;3(1):vbad039. doi:10.1093/bioadv/vbad039

17. Gross SM, Dane MA, Smith RL, Devlin KL, McLean IC, Derrick DS, et al. A multi-omic analysis of MCF10A cells provides a resource for integrative assessment of ligand-mediated molecular and phenotypic responses. Commun Biol. 2022 Oct 7;5(1):1066. doi:10.1038/s42003-022-03975-9

18. Ksionda O, Limnander A, Roose JP. RasGRP Ras guanine nucleotide exchange factors in cancer. Front Biol. 2013 Oct;8(5):508–32. doi:10.1007/s11515-013-1276-9

19. Hsu TC, Rodrigues GOL, Winer H, Hixon JA, Li W, Tarasova NI, et al. A Focused Review of Ras Guanine Nucleotide-Releasing Protein 1 in Immune Cells and Cancer. IJMS. 2023 Jan 13;24(2):1652. doi:10.3390/ijms24021652

20. Mason JM, Morrison DJ, Albert Basson M, Licht JD. Sprouty proteins: multifaceted negative-feedback regulators of receptor tyrosine kinase signaling. Trends in Cell Biology. 2006 Jan;16(1):45–54. doi:10.1016/j.tcb.2005.11.004

21. Masoumi-Moghaddam S, Amini A, Morris DL. The developing story of Sprouty and cancer. Cancer Metastasis Rev. 2014 Sep;33(2–3):695–720. doi:10.1007/s10555-014-9497-1

22. Ma H, Nie X, Luo D, Wang X, Liu Q, He L, et al. Overexpression SPRY2 Suppresses Esophageal Squamous Cell Carcinoma Progression Via Inactivation of ERK/AKT Signaling. International Journal of Morphology. 2024;42(1):154.

