## Supplemental Info for "A systematic mechanistic interrogation of machine learning-inferred biological associations"

*Correspondence: cemal.erdem@umu.se

**Supplementary Methods**

***Quantitative comparison of the tested associations***

To compare the four cases with one criterion, we report for each perturbation the 48-hour change of the readout that corresponds to the MOBILE partner in the three stimulation conditions, and the number of model species whose 48-hour level changes by more than 10% (Figure 4, Tables S1). An association is called supported when the partner readout changes by more than 20% in the predicted context and by less than 10% in the other contexts, non-specific when a downstream readout changes by more than 10% in every context while the partner itself does not. An association is labelled not supported when the partner readout changes by less than 10% in every context.

***PI3K stoichiometry control***

Because the PIK3R1 downregulation did not alter PI3K signaling, we tested whether this was due to buffering by the excess of the regulatory subunit. The translation rate constants of PIK3CA and PIK3CB (vTL73 and vTL74, which produce the lumped catalytic subunit PI3KC1) were multiplied by a factor of 1, 4, 9 or 20, the model was re-equilibrated at each level (1000 hours without ligands and 24 hours with IGF1), and the PIK3R1 was downregulated in the 48-hour window as before. Each downregulation is compared with the unperturbed simulation at the same synthesis level, so that the reported changes isolate the effect of the downregulation. The models with increased synthesis have a higher basal PI3K/AKT activity and are used only as a control of the mechanism, not as predictions (Figure S1).

**Table S1: Implementation of the perturbations in SPARCED-IFNG.** Each rate constant is set to zero (or, for the degradation of pC8, increased) at the start of the 48-hour stimulation window, all other parameters kept at their default (published) values. CASP8 is knocked down at the protein level because stopping its transcription alone removes only a quarter of the long-lived pro-caspase-8 within 48 hours (half-life of about 82 hours in the model and pC8 is also translated from CASP10 mRNA).

| **MOBILE association (context)** | **Perturbation** | **Reaction rate constant set to zero**  **(rate law in Supplementary File 12)** | **Effect on the perturbed product at 48hr** | **Readout for the partner gene** |
| --- | --- | --- | --- | --- |
| JUN-RASGRP1 (HGF) | GRP downregulation | RASGRP3 gene activation (vGac83) | GRP protein  (-66%) | JUN observable (cJun + pcFos_cJun) |
| PIK3CD-SPRY2 (HGF) | SPRY2 upregulation | SPRY2 mRNA degradation (vTCd68) | SPRY2 protein (Sp)  (50-fold up) | ppAKT observable;  PIP3;  receptor-bound PI3K1 |
| CASP8-MCL1 (IFNG) | CASP8 downregulation | pC8 translation from CASP8 and CASP10 mRNAs (vTL35, vTL36);  pC8 degradation (vTLCd30) increased 10-fold | Pro-caspase-8 (pC8)  (-98%) | Total Bcl2 family (Bcl2_tot);  cPARP |
| CASP8-PIK3R1 (IFNG) | PIK3R1 downregulation | PIK3R1 translation (vTL77) | Lumped regulatory subunit PI3KR1  (-58%) | CASP8/10 observable;  cPARP |

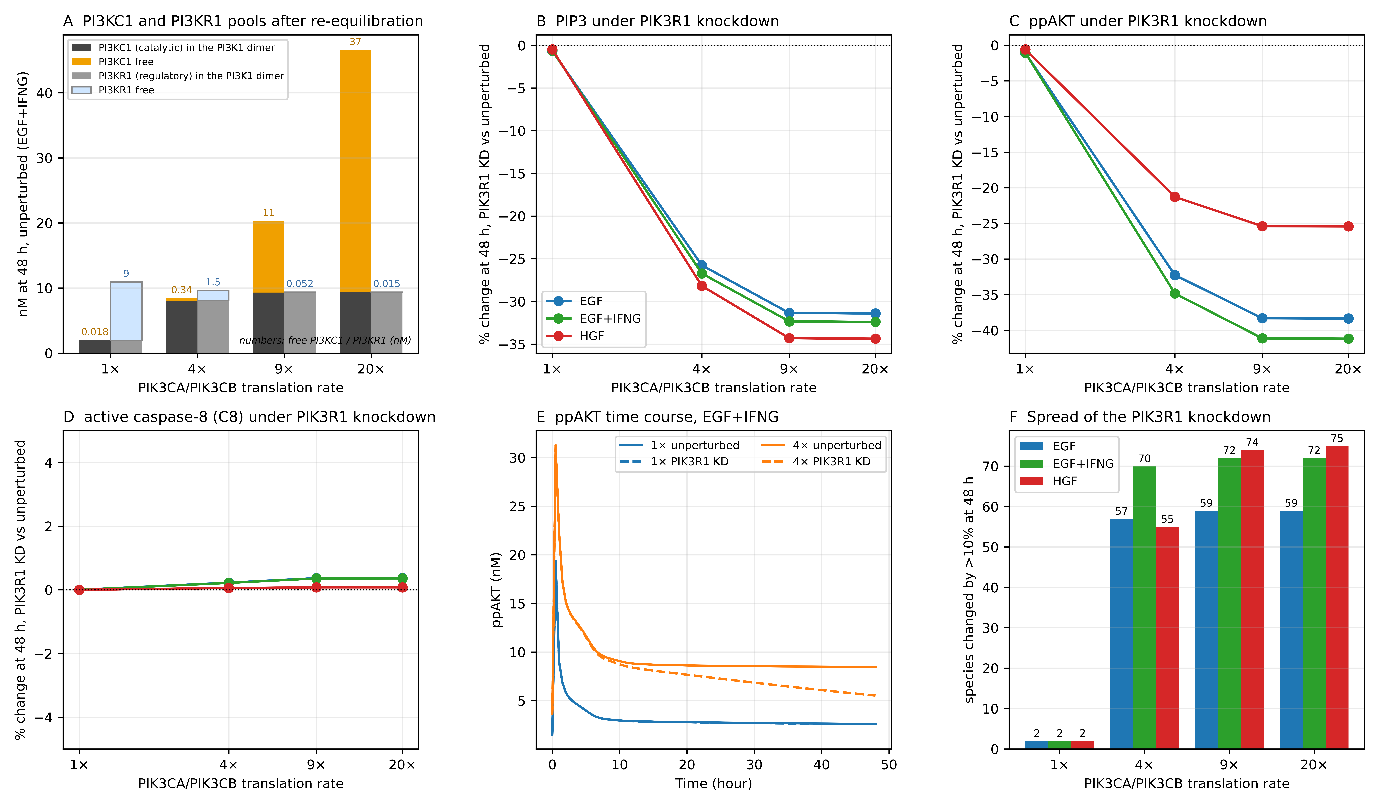

**Figure S1: PI3K stoichiometry control for the PIK3R1 knockdown.** The translation of PIK3CA and PIK3CB, which produce the lumped catalytic subunit PI3KC1, was multiplied by 1, 4, 9 or 20, every change is relative to the unperturbed model at the same synthesis level. (A) Catalytic (PI3KC1) and regulatory (PI3KR1) subunit pools (EGF+IFNG, 48 hours, unperturbed), each split into the part bound in the PI3K1 dimer and the free part. The numbers give the free amounts in nM. At the published synthesis level (1x) the free regulatory subunit (9 nM) exceeds the total catalytic subunit (2 nM) about four-fold. (B, C) Change of PIP3 and ppAKT levels at 48 hours under the knockdown. (D) Change of active caspase-8 (C8), which stays below 0.5% at every level. (E) ppAKT time courses at the published (1x) and at four-fold synthesis under EGF+IFNG. Solid lines, unperturbed; dashed lines, perturbation. (F) Number of species with concentrations changed by more than 10% at 48 hours.
